# Frontal midline theta top-down modulates hippocampus during sequential working memory integration

**DOI:** 10.64898/2026.12.28.777080

**Authors:** Paul Weger, Maxime Verwoert, Louis Wagner, Albert Colon, Ilse van Straaten, Johannes P. van Dijk, Yasin Temel, Pieter Kubben, Christian Herff

**Affiliations:** Department of Neurosurgery, Mental Health and Neuroscience Research Institute, Maastricht University, Maastricht, The Netherlands; Academic Center for Epileptology, Kempenhaeghe/Maastricht University Medical Center, Heeze, The Netherlands; Department of Electrical Engineering, Eindhoven University of Technology, Eindhoven, The Netherlands; Department of Neurology, Mental Health and Neuroscience Research Institute, Maastricht University, Maastricht, The Netherlands; Department of Neurosurgery, Maastricht University Medical Center, Maastricht, The Netherlands

## Abstract

Holding information in mind and flexibly combining it is a core function of working memory, in which frontal midline theta, an established EEG biomarker of cognitive load, plays a key role. Yet its precise neural generators and their interplay with other memory-relevant regions such as the hippocampus remain unclear. Here, we recorded intracranial electroencephalography (iEEG) in epilepsy patients during a sequential visuospatial working memory task, revealing transient hippocampal theta during encoding and retrieval, which is modulated by task difficulty and success. Theta power in the dorsomedial prefrontal cortex (dmPFC) and anterior cingulate cortex (ACC) instead ramps up and continuously scales with memory load, while neighboring frontal regions show distinctively different dynamics, pointing to the dmPFC and ACC as putative generators of frontal midline theta. At the network level, the dmPFC exhibits low-frequency synchronization with both the ACC and the hippocampus exclusively during late encoding, with directionality analyses indicating top-down prefrontal influence. Together, our findings link frontal midline theta to its neural generators and reveal how the dmPFC orchestrates frontotemporal interactions supporting working memory.

## Introduction

Mentally combining information beyond the immediate sensory input allows humans to solve complex problems and flexibly react to changing environments. This capacity is supported by working memory, which relies on a distributed network of brain regions to maintain and manipulate information over short periods of time^1,2^. Key cortical and subcortical nodes of this network include the prefrontal cortex (PFC) and the medial temporal lobe (MTL), particularly the hippocampus^1,3–7^.

The hippocampus is best known for its role in forming and retrieving episodic memories by binding separate elements of an experience, such as objects, locations, and their temporal order, into coherent episodes^8–10^. Increasing evidence shows that it is also engaged during working memory, with hippocampal theta oscillations being one of the most consistently reported signatures^11–15^. Direct recordings have further revealed persistent hippocampal firing throughout delay periods, alongside theta-gamma phase-amplitude coupling that scales with memory load and predicts performance^3,6,7,16,17^. Causal evidence supports this role by demonstrating transient impairments of working memory during electrical stimulation, while lesion studies reveal lasting deficits in maintaining the temporal order of sequences^18–20^.

The PFC is classically associated with higher-level cognitive control, which guides behavior according to current goals and context. During working memory, this control is reflected in the PFC’s role in organizing, prioritizing, and manipulating the information held in mind^1,8,21,22^. Prior research identified sustained high frequency activity during delay periods^23–25^, while theta oscillations have been linked to the prioritization of relevant over irrelevant content^26,27^. Stimulation studies further demonstrated enhanced working memory performance under prefrontal theta stimulation^27–29^, whereas lesions disrupted the selection of relevant information and the use of mnemonic strategies^30,31^.

Non-invasive recordings have consistently identified theta oscillations over frontocentral electrodes, termed frontal midline theta, as a key signature of cognitive load, with power tracking memory load and predicting individual performance^32–34^. Source reconstruction studies suggest that this rhythm might originate from the dorsomedial PFC (dmPFC) and anterior cingulate cortex (ACC)^35–37^, while intracranial recordings have provided mixed evidence. Prior work found load-related increases in low-frequency power most prevalent along the medial wall from frontal to parietal cortex^38^, while a later study found elevated theta in the dorsal ACC that did not scale with memory load^14^. Load was instead reflected in the dorsolateral PFC (dlPFC), where theta decreased rather than increased as more items were held in mind. More recently, a cross-modal comparison of scalp and intracranial EEG found similarity to frontal midline signals in a broad network spanning medial frontal, rostral-superior frontal, temporal, and occipital regions^39^. Which intracranial regions give rise to frontal midline theta, and whether their activity scales with memory load as observed at the scalp, therefore remains unresolved.

At the network level, hippocampal–prefrontal interactions are thought to rely on theta synchronization, which supports the exchange of information between both regions^8,40,41^. Multiple prefrontal subregions have been shown to couple with the MTL, including the dlPFC, which exerts top-down influence during the manipulation and suppression of memory content^5,42,43^, as well as the orbitofrontal and ventromedial PFC, whose synchrony tracks memory load and performance^6,44,45^. The dmPFC and ACC, however, have received comparatively little attention in this context, despite being the putative generators of frontal midline theta. In rodents, hippocampal bottom-up input to the medial PFC (analogous to the human dmPFC and ACC) supports the encoding of spatial working memory^46^ and strengthens with task difficulty^47^. In humans, ACC–MTL interactions have so far been observed only during episodic memory retrieval, including theta phase-locking of ACC neurons^48^ and strengthened connectivity during successful retrieval^49^. Interactions of the dmPFC and ACC with the MTL during working memory, however, remain largely unexplored, leaving open whether, how, and when the generators of frontal midline theta engage with the hippocampus.

Two fundamental questions therefore remain open. First, which precise intracranial sources underlie frontal midline theta, and how do their regional and corticocortical dynamics scale with cognitive demands? Second, does frontal midline theta arise from hippocampal input, does it drive hippocampal activity, or do both rhythms emerge in parallel^33^? To address these questions, we recorded intracranial EEG in epilepsy patients performing a sequential visuospatial working memory task, providing direct access to distributed nodes supporting working memory.

## Results

### Participants and task paradigm

Participants performed a computerized working memory task, in which a spatial pattern was sequentially revealed (Fig. 1a). In each trial, a path of seven tiles appeared one tile at a time on a 4×4 grid, with each tile being shown for 500 ms, resulting in an encoding phase of 3.5 s. As the complete path was never visible at once, participants had to mentally integrate the individual tiles into a coherent path before reproducing it by clicking the tiles in the correct order following the reveal (Fig. 1b). Memory load was manipulated through path complexity, with low-load paths having two turns or a regular pattern such as a diagonal, while high-load paths contained three to five turns without a geometric pattern (Fig. 2b, full set of paths in Supplementary Fig. 1).

**Figure 1.**
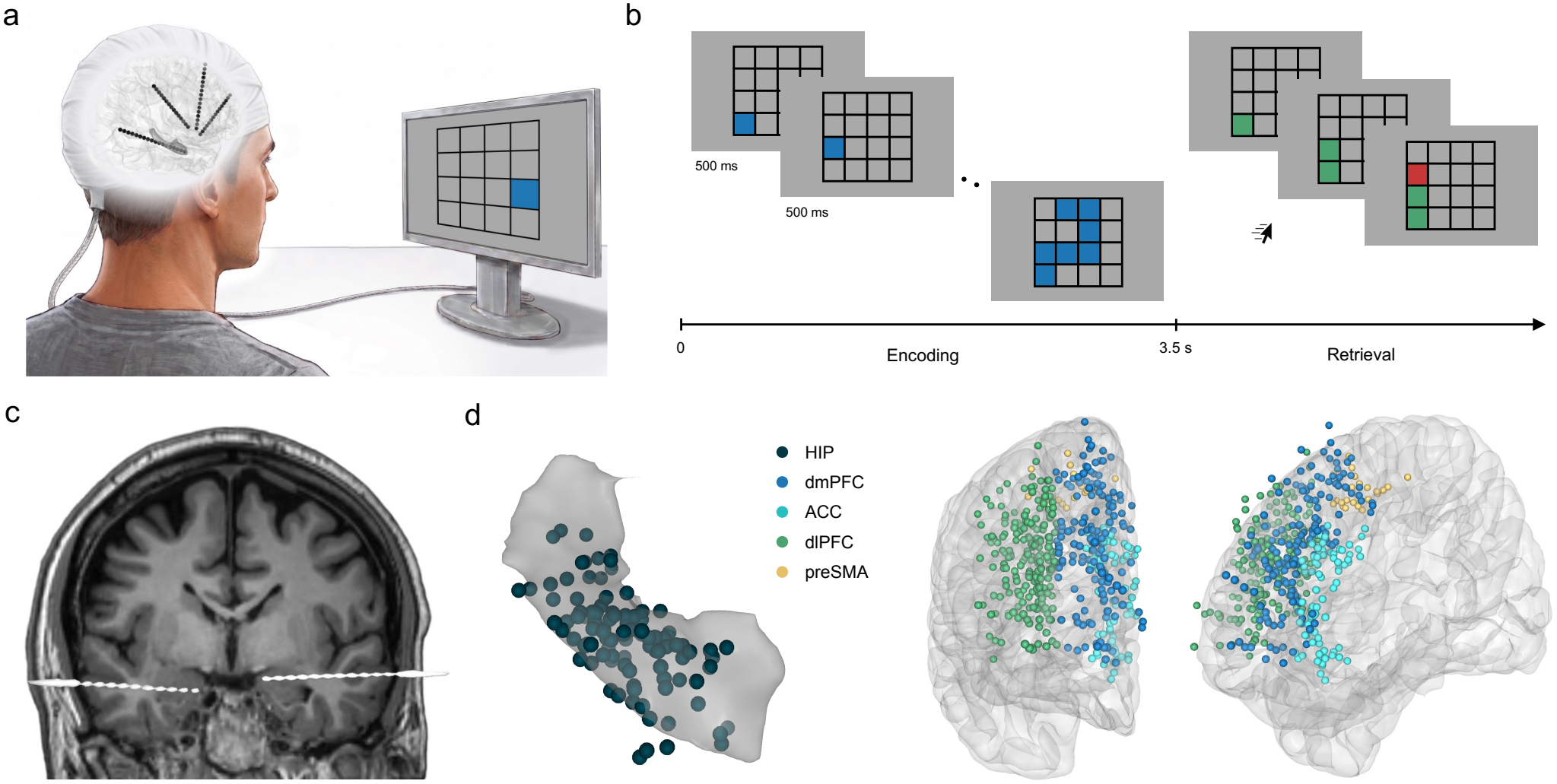
Task paradigm and electrode coverage. **a**, Schematic of a participant with intracranial electrodes performing the task. **b**, Paradigm of the sequential visuospatial working memory task. Seven tiles are sequentially revealed (500 ms each) during a 3.5 s encoding phase, followed by a retrieval phase in which participants reproduced the path by clicking tiles in order. **c**, Co-registered MRI and CT of an example participant with bilateral hippocampal electrodes. **d**, Electrode locations within the five regions of interest: HIP (100), dmPFC (130), ACC (78), dlPFC (173), and pre-SMA (21). All electrodes have been projected to the right hemisphere.

**Figure 2.**
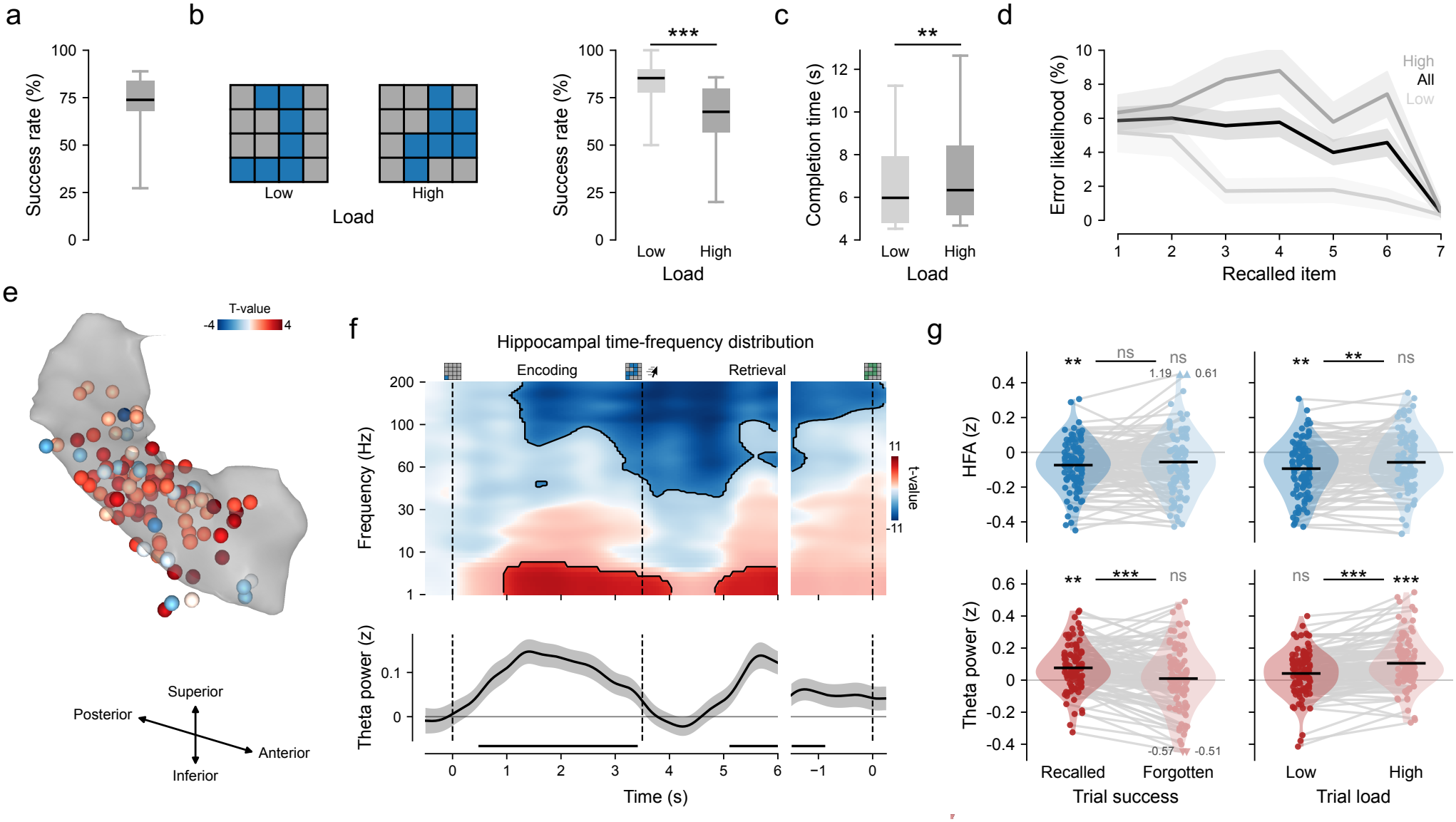
Transient hippocampal theta is modulated by memory load and trial success. **a**, Success rate across participants (box plots: median, inter-quartile range, and min-max whiskers). **b**, Left, example low- and high-load paths. Right, performance decrease under high load (two-sided logistic mixed-effects model, *p* = 4.6 × 10^−7^). **c**, Increased completion time under high memory load (two-sided linear mixed-effects model, *p* = 0.0024). **d**, Error likelihood across item positions for all, low-load, and high-load trials (mean ± s.e.m.). **e**, Hippocampal electrodes colored by theta *t*-values during encoding (two-sided paired t-test against pre-encoding baseline, bilateral electrodes have been projected to one hemisphere). **f**, Top, hippocampal time-frequency representation (t-valued) across encoding and retrieval (with significant bins opaque and outlined in black, two-sided paired *t*-test, fdr-corrected for multiple comparisons, *p* < 0.01). Bottom, hippocampal theta power (mean ± s.e.m., bars indicate significant differences from baseline via two-sided paired t-test, *p* < 0.05). Data is aligned to either the encoding phase (left), or the final tile selection (right). **g**, Theta (4-8 Hz) and high frequency activity (HFA, 50-150 Hz) during encoding (0-3.5 s) for recalled vs. forgotten and low- vs. high-load trials (dots represent electrodes, black bars the mean, grey lines connect the same electrodes, some values beyond the y-axis limits are shown as triangles but were included in all statistics. Asteriks indicate differences from baseline and between conditions, tested via two-sided linear mixed-effects models correcting for participants and electrodes).

We recorded iEEG from 14 participants (6 female, aged 22 to 52 years) undergoing clinical monitoring for drug-resistant epilepsy. Implantation sites broadly covered frontal and temporal regions, from which we selected five regions of interest based on their relevance to working memory and sufficient electrode coverage across participants. This resulted in the inclusion of 100 electrodes in the hippocampus (HIP), 130 in the dorsomedial PFC (dmPFC), 78 in the anterior cingulate cortex (ACC), 173 in the dorsolateral PFC (dlPFC), and 21 in the pre-supplementary motor area (preSMA, exemplary implantation scheme in Fig. 1c, full set of electrode locations in Fig. 1d).

### Task complexity effectively modulates performance

Behavioral performance was quantified as the percentage of correctly completed trials, yielding a mean success rate of 71% across participants, with individual success rates ranging from 27% to 88%. Performance decreased significantly with increasing memory load, with median success rates declining from 85% under low load to 67% under high load (logistic mixed-effects model with participant as random intercept: OR = 0.33, *β* = −1.11, *p* = 4.6 × 10^−7^, Fig. 1a-b).

Completion time increased significantly with memory load, rising from 5.9 s under low load to 6.3 s under high load (linear mixed-effects model: *β* = 0.076, *p* = 0.0024, Fig. 1c). Across the reproduced sequence, error likelihood decreased with item position, indicating that errors occurred predominantly early in the sequence. High-load trials showed consistently higher error rates than low-load trials across all positions, whereas the final item was associated with a particularly low error rate of 0.4%, suggesting that participants who correctly reproduced the preceding items were also highly likely to complete the path (Fig. 1d).

### Transient hippocampal theta increases during encoding and retrieval

Hippocampal electrodes showed a largely consistent increase in theta power during encoding relative to baseline, distributed along the hippocampal long axis without a clear anterior-posterior gradient (Fig. 2e). Additional analyses confirmed comparable effects across the left and right hippocampus (Supplementary Fig. 2), and data from both hemispheres were therefore pooled in subsequent analyses. Across successful trials, theta power rose transiently during encoding, peaking around mid-encoding and returning to baseline after approximately 3.5 s. This increase remained significant for 3 s and spanned frequencies from 1 to 8 Hz (Fig. 2f). In contrast, high-frequency activity decreased throughout encoding and retrieval, with the strongest suppression immediately after the encoding period.

We next examined whether hippocampal activity during encoding reflected task variables such as trial success and memory load. Theta (4-8 Hz) and high frequency activity (HFA, 50-150 Hz) were averaged across the encoding period and compared to the pre-encoding baseline (1 s) as well as between conditions using linear mixed-effects models correcting for participants and electrodes nested within them (Fig. 2g). We observed a general increase in theta power during encoding relative to baseline, with the exception of forgotten trials (remembered *p* = 0.003, forgotten *p* = 0.31). Between conditions, theta power was significantly higher in recalled compared to forgotten trials (*β* = 0.075, *p* = 3.9 × 10^−10^), as well as in high- compared to low-load trials (*β* = 0.049, *p* = 5.2 × 10^−5^). HFA, in contrast, was generally suppressed during encoding and did not distinguish between recalled and forgotten trials (*p* = 0.44), while suppression was significantly weaker under high than under low load (*β* = 0.032, *p* = 0.0049).

### Frontal midline theta reflects load-dependent ramping in the dmPFC and ACC

Because tiles were revealed one at a time, the amount of information held in mind accumulated steadily over the course of encoding. We therefore asked whether prefrontal activity reflected this progressive build-up of memory load by computing the Pearson correlation between theta power and time during encoding for each channel (Fig. 3a). We found channels with strong positive correlations to be located predominantly in medial prefrontal regions, while lateral channels showed generally weaker or negative correlations (Fig. 3b).

**Figure 3.**
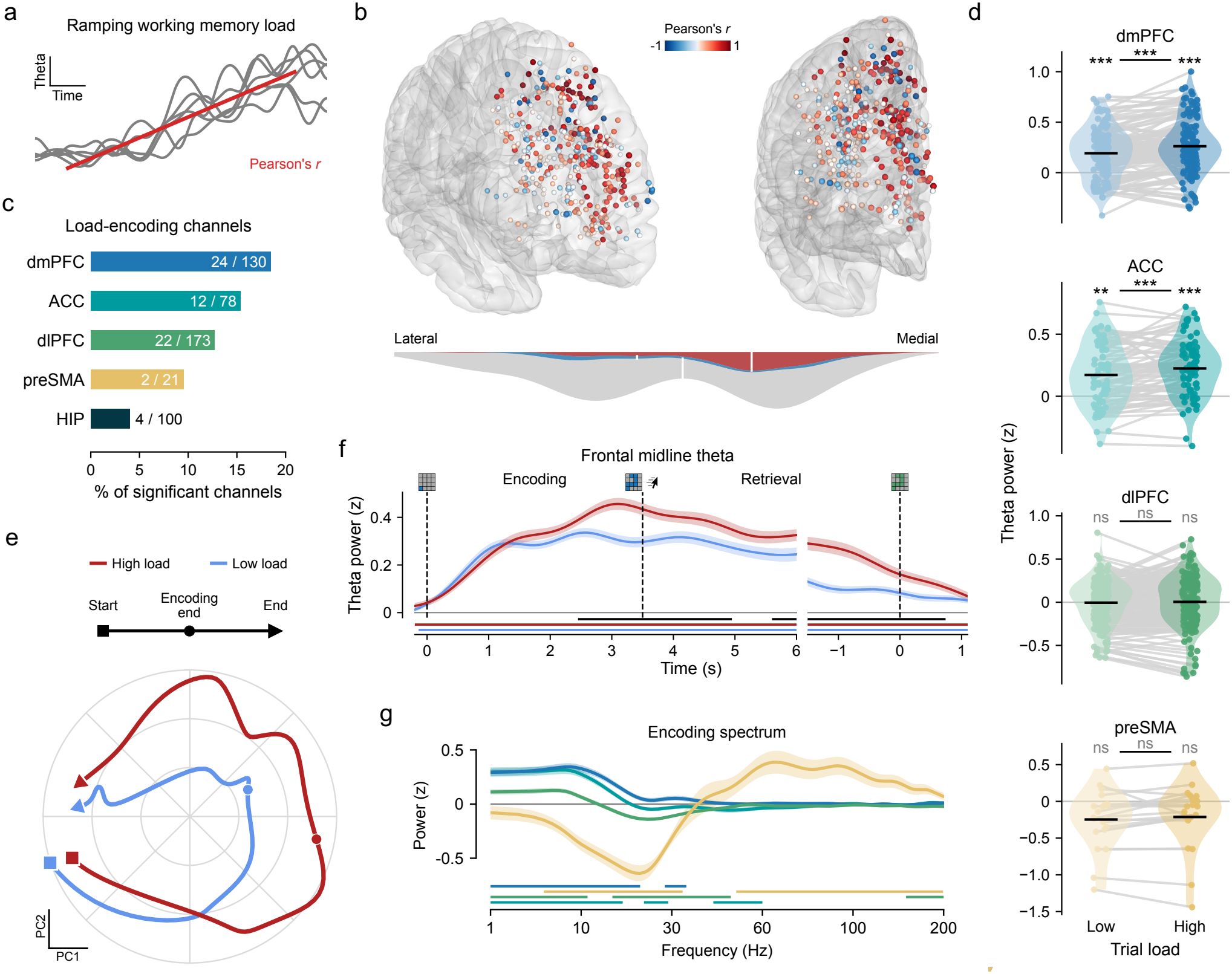
Frontal midline theta reflects load-dependent ramping in the dmPFC and ACC. **a**, Ramping theta during encoding (example trials), quantified by Pearson’s *r* between time and theta power. **b**, Top, ramping theta in predominantly medial prefrontal regions. Bottom, distribution of positively (red) and negatively (blue) correlated channels along the lateral-medial axis (all channels: gray; medians: white lines; two-sample Kolmogorov–Smirnov test; pos. vs all: p < 0.001, pos. vs neg.: p = 0.002, neg. vs all: p = 0.4). Electrodes projected to one hemisphere. **c**, Proportion of channels with significant load-dependent theta per region (two-sided paired *t*-test across trials for every electrode, p < 0.05 count as significantly load-modulated). **d**, Theta power during low- and high-load trials per region. Asterisks above violins indicate differences from baseline, and between violins indicate differences between conditions (two-sided linear mixed-effects models, dmPFC: p < 0.001, ACC: p < 0.001, dlPFC and preSMA: not significant). **e**, State-space trajectories of medial frontal theta (dmPFC and ACC) during low- and high-load trials (blue and red respectively, first two principal components explain 47.2% and 20% of the variance. Polar coordinate system used for visualization). **f**, Medial frontal theta power (dmPFC and ACC) during encoding and retrieval (mean ± s.e.m.; colored bars: differences from baseline; black bar: differences between conditions; two-sided paired *t*-tests, p < 0.05. Time axis is split due to the alignment to the encoding and retrieval phase). **g**, Encoding power spectrum per region (mean ± s.e.m.; bars indicate frequencies differing from pre-encoding baseline; two-sided paired *t*-tests, p < 0.05).

Next, we quantified this distribution by using kernel density estimation of electrode locations along the medial-lateral axis of the PFC (Fig. 3b, bottom). Positively correlated channels were located significantly more medially than the overall channel distribution (red vs. gray; two-sample Kolmogorov–Smirnov test, p = 9.5 × 10^−6^, D = 0.319), with a clear peak in the dmPFC. Conversely, negatively correlated channels were positioned significantly more laterally than the positively correlated channels (p = 0.0025, D = 0.433), while no significance was detectable in relation to the overall distribution (p = 0.4, D = 0.188).

Beyond ramping dynamics, we tested which channels distinguished between low- and high-load trials based on their theta power between 3 and 6 s. The choice of this window was motivated by the task structure, as the first tiles of low- and high-load paths are largely indistinguishable, so that differences in complexity only arise during late encoding and extend into early retrieval. We found the largest proportion of load-sensitive channels (tested across trials for every electrode using a two-sided Welch *t*-test, p < 0.05) in the dmPFC (24 of 130, 18%), followed by the ACC (12 of 78, 15%), whereas proportions were lower in the dlPFC (22 of 173, 13%) and pre-SMA (2 of 21, 11%). Hippocampal contacts exhibiting significant load-related responses in this time window were found to be notably

Comparing theta power within the same interval at the region level revealed a largely similar pattern (Fig. 3d). Theta was elevated relative to the pre-encoding baseline in both load conditions in the dmPFC and ACC, but not in the dlPFC or pre-SMA. When comparing conditions, we found a significant increase in power under high load in the dmPFC and ACC, but not in the dlPFC or pre-SMA (two-sided linear mixed-effects models correcting for participants and electrodes; dmPFC: *β* = 0.107, p = 3.6 × 10^−18^; ACC: *β* = 0.066, p = 2.1 × 10^−6^; dlPFC and pre-SMA: *p* > 0.05).

Next, we looked into the temporal dynamics of frontal midline theta throughout the task by pooling electrodes from the dmPFC and ACC, given their comparable load sensitivity (Fig. 3f). Theta power ramped up continuously throughout encoding, plateauing briefly after it and subsequently declining over the course of retrieval. Under high load, theta rose to a higher maximum than under low load (0.46 vs. 0.34 z) and peaked later (at 3.1 s vs. 2.6 s). The two conditions diverged from approximately 2.5 s onward, as theta remained largely stable under low load while it continued to rise under high load, with significant differences from 2.5 s after encoding onset until 0.7 s after the path was correctly reproduced, with an intermediate gap between 4.9 and 5.6 s. Both conditions remained significantly above baseline throughout the whole trial (two-sided paired *t*-tests across electrodes).

At the population level, we represented frontal midline theta as a trajectory through a low-dimensional state space, in which each point reflects the joint theta activity of dmPFC and ACC electrodes at a given moment. This space was defined by the first two principal components of the theta time courses, which together explained 67.2% of the variance (Fig. 3e). Both conditions started from nearby states at approximately 180^°^ and followed a counter-clockwise rotation through state space, before returning close to their initial state once the path had been reproduced. Under high load, this rotation spanned a considerably larger amplitude, with the two trajectories becoming clearly separable from mid-encoding until the end of the trial.

Power spectra during encoding differed considerably across prefrontal regions (Fig. 3g), with the dmPFC and ACC showing strongly elevated power across the extended theta range (1-10 Hz) that declined towards higher frequencies. The dlPFC exhibited only slightly elevated theta together with reduced beta power, whereas beta power in the dmPFC remained slightly elevated. The pre-SMA followed a largely different profile, with reduced power across the theta and beta range, while exclusively showing elevated high-frequency activity (55-200 Hz; two-sided paired *t*-tests against pre-encoding baseline).

### Dorsomedial PFC as network hub

As working memory does not solely rely on regional activity but likewise on coordinated interactions across distributed brain networks, we next examined how prefrontal subregions and the hippocampus communicated during different task phases. Using pairs of simultaneously recorded electrodes, we quantified coupling between regions using imaginary coherence^50^, which captures time-lagged interactions and is therefore more robust to volume conduction, a common reference, or other referencing artifacts compared to regular coherence (Fig. 4a).

**Figure 4.**
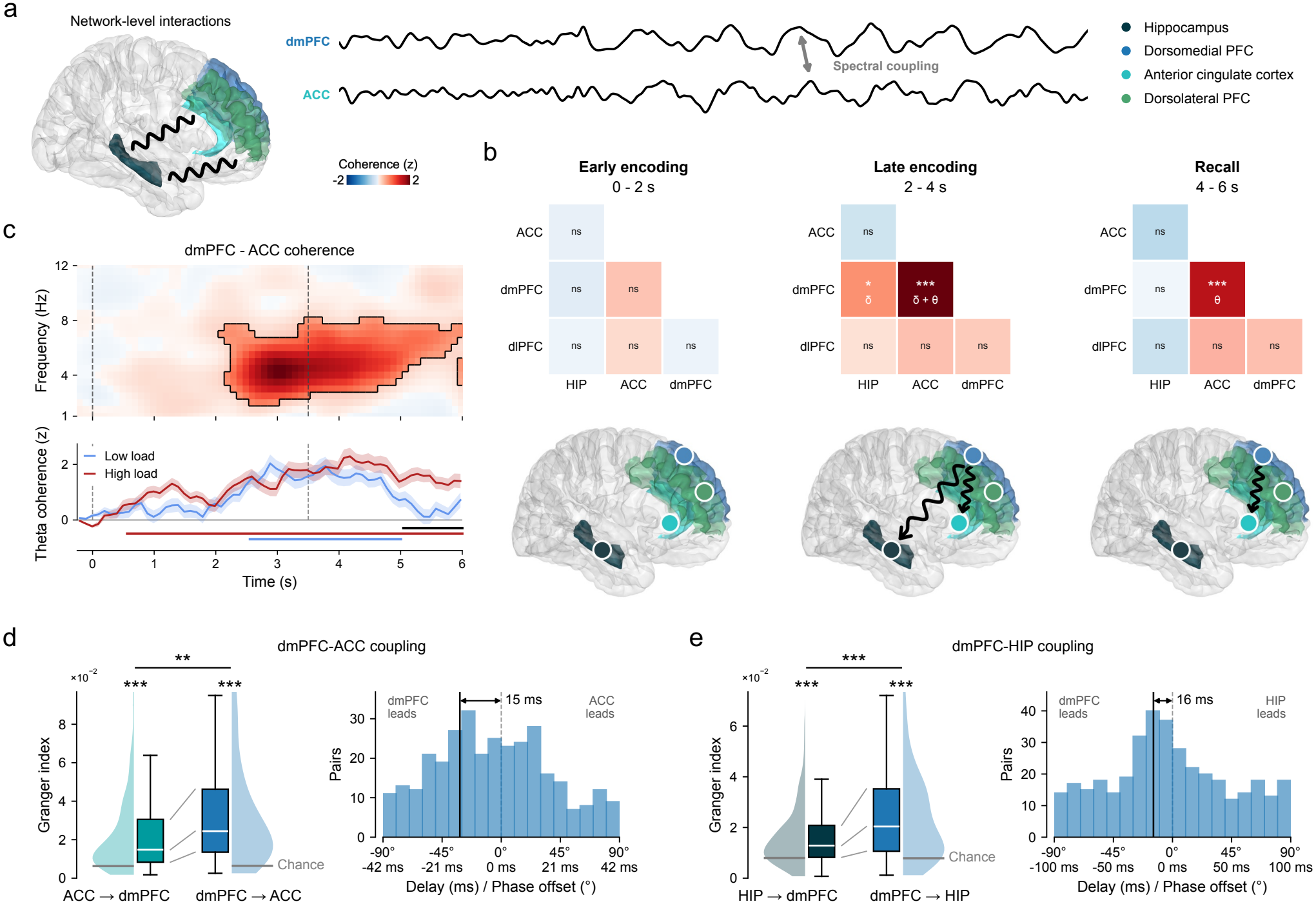
Network-level interactions. **a**, Schematic of inter-regional coupling, illustrated by an example trial of dmPFC and ACC theta showing time-lagged synchrony. **b**, Cross-regional theta coupling (imaginary coherence; delta: 1-4 Hz, theta: 4-8 Hz) in early encoding (0-2 s), late encoding (2-4 s; memory integration), and retrieval (4-6 s) relative to pre-encoding baseline (two-sided linear mixed-effects models correcting for participants and electrodes, p < 0.05). **c**, Corticocortical dmPFC-ACC synchrony during memory integration (2-4 s). Top, time-frequency representation (two-sided linear mixed effects model, *p* < 0.05; significant regions outlined in black). Bottom, theta coherence over time (mean ± s.e.m.; two-sided linear mixed-effects models; bars indicate differences from baseline and between conditions). **d**, Directionality and delay of dmPFC-ACC coupling. Left, spectral theta Granger causality per direction (linear mixed-effects models against trial-shuffled surrogate baseline and between directions). Right, pairwise theta phase differences with a median delay of 15 ms (dmPFC leading). **e**, Directionality and delay of corticosubcortical dmPFC-hippocampus coupling, as in **d** with dmPFC leading the hippocampus by 16 ms.

We divided each trial into three intervals reflecting distinct task demands: early encoding (0-2 s), when the first tiles were presented, late encoding (2-4 s), when individual tiles had to be integrated into a coherent path, and retrieval (4-6 s), when the path was reproduced. Within each interval, coupling was expressed relative to a pre-encoding baseline (1 s) and computed separately in the theta (4-8 Hz) and delta (1-4 Hz) bands for all region pairs (Fig. 4b). The pre-SMA was excluded from this analysis due to insufficient simultaneous coverage with other regions across participants.

First, we examined corticocortical synchronization between the dmPFC and ACC, the putative generators of frontal midline theta. Despite theta activity rising in both regions during early encoding (Fig. 3f), no significant coupling emerged between them in either frequency band (Fig. 4b). Only during late encoding, when participants had to integrate the individual tiles into a coherent path, did we observe strong dmPFC-ACC synchrony in both the theta and delta bands that persisted into retrieval.

The time-frequency representation of dmPFC-ACC coherence revealed a sharp increase between 2 and 8 Hz from approximately 2 s onwards (Fig. 4c). High-load trials showed prolonged coupling with significantly higher coherence after 5 s. Spectral Granger causality in the theta range revealed that interactions were predominantly directed from the dmPFC to the ACC (*β* = 0.001, *p* = 0.007), although both directions exceeded their trial-shuffled chance level (ACC leads: *β* = 0.017, *p* = 1.7 × 10^−10^; dmPFC leads: *β* = 0.027, *p* = 1.3 × 10^−10^; Fig. 4d, left). Consistent with this finding, pairwise theta phase differences indicated a median delay of 15 ms with the dmPFC leading (Fig. 4d, right).

Although both the dmPFC and hippocampus showed elevated theta activity from the beginning of the trial (Fig. 2f, 3f), they synchronized exclusively during late encoding, when participants needed to integrate the individual tiles into a coherent path (Fig. 4b). This coupling was confined to the delta band (1-4 Hz), in which spectral Granger causality revealed top-down influence from the dmPFC to the hippocampus (*β* = 0.009, *p* = 0.00012). Nevertheless, the activity of each region predicted the future activity of the other beyond its own past, with both directions exceeding their trial-shuffled chance level (HIP leads: *β* = 0.007, *p* = 3.1 × 10^−6^; dmPFC leads: *β* = 0.016, *p* = 1.3 × 10^−9^; Fig. 4e, left). Phase lags were more narrowly distributed compared to the dmPFC-ACC distribution, with a median delay of 16 ms and the dmPFC leading (Fig. 4e, right).

Lastly, we assessed the robustness of the Granger causality estimates by reversing the signals in time and by varying the VAR model order defining the maximum delay at which directed interactions can be detected (Vector autoregressive model order, Supplementary Fig. 4a-d). For both the dmPFC–ACC and dmPFC–hippocampus connections, time reversal inverted the dominant direction of influence. This is expected for genuine temporal precedence, but not for spurious directionality arising from volume conduction or common input. Across model orders of 30, 40 and 50 (corresponding to maximal delays of 470, 625 and 780 ms), the dmPFC-led directionality and the above-chance coupling in both directions remained significant.

## Discussion

In this study, we leveraged intracranial electrophysiology in 14 patients with drug-resistant epilepsy to examine the involvement and interplay of frontotemporal regions during a working memory task. We describe distinct theta dynamics in the hippocampus and prefrontal cortex, including the generators of frontal midline theta, along with directed network-level interactions between them.

Behavioral performance varied considerably across participants, with a mean success rate of 71% and errors occurring predominantly early in the reproduced sequence (Fig. 2a-d). Both success rate and completion time differed significantly between low- and high-load trials, confirming that path complexity effectively manipulated working memory load. Paths with more turns and without a regular geometric pattern were thus harder to memorize and integrate into a coherent representation.

Hippocampal theta exhibited broad increases across low frequencies (1-8 Hz) during both encoding and retrieval, while briefly returning to baseline in between (Fig. 2e, f). Prior work has classically linked slow oscillations in the MTL to episodic and associative memory as well as spatial navigation^12,13,48,51–56^, while elevated hippocampal theta during working memory has become increasingly evident^5,14,15,42^. Yet, how these dynamics relate to performance and cognitive demand is not yet fully understood.

We found low-frequency encoding power to be modulated by trial success and memory load, with higher theta linked to both successful recall and more complex demands (Fig. 2g). Previous studies on the relation of hippocampal theta to performance during working memory have yielded mixed results, with some reporting no link to behavior^14^ and others linking theta increases to better performance^42^. In contrast, higher memory load has been associated more consistently with increased theta power and duration^14,16,57^, while being more prominently described for cross-frequency coupling and interregional connectivity^6,17,58,59^. Our work therefore confirms load-related increases in low-frequency power and provides further evidence linking increased hippocampal theta to successful performance during working memory.

Hippocampal HFA, commonly considered a proxy for local neuronal firing^60–62^, showed a sustained suppression throughout encoding and retrieval, which was weaker under high load (Fig. 2f, g). A similar decrease has been reported during a visuospatial memory task^13^, whereas other studies observed increased HFA for subsequently remembered items^51,63^. Although persistent hippocampal firing during delay periods has been a prominent finding in single-neuron recordings^3,7,16,64^, our study design is difficult to compare, as it lacks a classical delay period and relies on summed population activity, which may not capture firing confined to sparse neuronal subsets^62^. Our results therefore confirm hippocampal HFA suppression during visuospatial memory encoding and extend these findings by demonstrating modulation by task difficulty, suggesting increased local recruitment under high load.

Frontal midline theta is among the most robust electrophysiological signatures of prefrontal involvement in working memory^32–34^, yet its precise neural origin remains debated^35–37^. Prior work generally agrees on elevated theta along the medial wall from frontal to parietal^14,38,39^, whereas load-dependent theta in the dorsal ACC has been inconsistent^14,38^, and fine-grained mapping at high spatial resolution is still lacking.

Here, we confirm the dmPFC and ACC as principal sources of frontal midline theta, with several observations supporting this notion: First, both regions showed the strongest theta power during encoding (Fig. 3g). Second, theta ramped up most notably in medial prefrontal regions as information accumulated throughout encoding (Fig. 3b). Third, both regions displayed the highest proportion of load-sensitive channels (Fig. 3c) while being the only ones in which theta power increased significantly with memory load (Fig. 3d). The pre-SMA, despite its medial location, showed reduced low-frequency power during encoding and no load dependency. The dlPFC likewise diverged from this pattern, showing only slightly elevated theta without load modulation.

Beyond this regional specificity, medial prefrontal theta followed a characteristic temporal profile with load-sensitive ramping and subsequent decline (Fig. 3f), consistent with increasing cognitive effort over the course of the task. At the population level, these dynamics were reflected by counter-clockwise trajectories through a two-dimensional state space, which spanned a larger amplitude under high load (Fig. 3e).

Notably, frontal midline theta plateaued 2.5 s after encoding onset under low load but continued to rise under high load (Fig. 3f), which may seem counterintuitive given that information continued to accumulate in both conditions until the final tile was presented. One possible explanation is that frontal midline theta tracks the expected demand of integrating new information rather than strictly the number of presented items, as low-load paths could be anticipated after four to five of the seven tiles.

Network-level interactions of the generators of frontal midline theta have remained largely unexplored, as simultaneous recordings with other cortical and subcortical areas are rare in humans. Here, the dmPFC and ACC synchronized at 2-8 Hz during late encoding and early retrieval, as participants integrated individual tiles into a coherent path (Fig. 4b, c). Both cortical drivers of frontal midline theta thus ramped up independently within the first two seconds and only later synchronized, which may reflect a shift from parallel processing to cooperation once memory integration was required. Coupling lasted longer under high load, potentially reflecting the additional time needed to integrate more complex paths. This interaction was predominantly directed from the dmPFC to the ACC, pointing to a leading role of the dmPFC within the medial prefrontal cortex (Fig. 4d). A median delay of 15 ms may reflect direct axonal connections, rather than polysynaptic transmission through a wider network.

Beyond the medial prefrontal cortex, the dmPFC also synchronized with the hippocampus in the delta band during late encoding (Fig. 4b). This interaction was again directed from the dmPFC to the hippocampus with a median delay of 16 ms (Fig. 4e), further supporting the leading role of the dmPFC in coordinating frontotemporal interactions. This directionality contrasts with earlier rodent work, in which hippocampal input to the medial PFC supported the encoding of spatial working memory which strengthened with task difficulty^46,47^.

In humans, however, top-down prefrontal influence on the hippocampus has been repeatedly observed during working memory, most prominently for the dlPFC during activate manipulation of memory content^42,43^. Prefrontal theta was further found to guide MTL activity during domain-general prioritization of memory content, whereas the reverse direction was specific to the selection of spatiotemporal information^5^. Our findings extend this top-down influence to the dmPFC, thereby linking frontal midline theta to hippocampal theta during the integration of sequential information.

Lastly, our work addresses the long-standing question whether frontal midline theta arises from hippocampal input, drives hippocampal activity, or emerges in parallel^33^. We find theta rising in both the hippocampus and the medial prefrontal cortex during early encoding without any detectable coupling between them (Fig. 2f, 3f, 4b). Frontal midline theta is therefore unlikely to simply reflect volume-conducted or relayed hippocampal activity and instead appears to emerge in parallel. Common input from another region, such as the visual cortex or thalamus, may underlie this shared rise, although our recordings did not allow us to identify such a source.

While our work provides new insights into frontal midline theta and its relation to the hippocampus, several limitations remain. First, we did not simultaneously record scalp EEG, so the link between intracranial dmPFC and ACC theta and scalp frontal midline theta is inferred rather than directly demonstrated. Second, Granger causality reflects predictive rather than causal relationships, and as a bivariate measure it cannot rule out common input from unrecorded regions. Third, our task did not include a classical maintenance period, as encoding transitioned directly into retrieval. This limits direct comparison with Sternberg paradigms, in which neural activity is typically examined during a delay between encoding and retrieval.

By leveraging simultaneous intracranial recordings across frontotemporal structures, we characterized how the hippocampus and the generators of frontal midline theta contribute to working memory. We thereby reveal the intracranial sources and network-level mechanisms underlying a widely used scalp marker of cognitive load, specifically highlighting the dmPFC as a key node linking prefrontal and hippocampal activity.

## Methods

### Participants

14 participants with drug-resistant epilepsy (6 female, age 22-52 years) underwent implantation of stereotactic electroencephalography (sEEG) electrodes to localize their seizure onset zone, with electrode placement based solely on clinical needs. Implantation took place at Maastricht University Medical Center (MUMC), the Netherlands, followed by approximately two weeks of monitoring at the Academic Center for Epileptology Kempenhaeghe. All participants provided written informed consent to take part in the research and for subsequent use of their data. The study was approved by the institutional review boards of Maastricht University and Epilepsy Center Kempenhaeghe (METC 20180451).

### Intracranial recordings

Neural activity was recorded with Microdeep intracerebral electrodes (Dixi Medical, Besançon, France), each shaft containing 5-18 contacts (2 mm contact length, 1.5 mm intercontact spacing, 0.8 mm diameter). Signals were acquired at 1024 Hz using either two to three Micromed SD LTM (Micromed S.p.A., Treviso, Italy) or Compumedics Okti amplifiers. For each participant, all contacts were referenced to a common white-matter contact free of epileptic activity. Neural data, game markers and behavioral events were synchronized via Lab Streaming Layer (LSL)^65^.

### Anatomical electrode localization

Electrode locations were determined from a presurgical T1-weighted MRI scan (3 Tesla) and a postsurgical CT scan for each participant. The pial surface was reconstructed from the MRI using FreeSurfer (https://surfer.nmr.mgh.harvard.edu/), allowing electrode positions to be co-registered with each participant’s individual brain model. Anatomical labels were assigned based on the Destrieux atlas^66^, combined with the FreeSurfer subcortical segmentation for structures such as the hippocampus^67^, using a custom version of the semi-automated Python package *img_pipe*^68^. For visualization, electrode locations were then warped to the MNI152 average brain. Following the approach used in previous work^69^, labels were manually refined in consultation with a trained neurosurgeon, with white-matter contacts adjacent to the cortex assigned to the nearest cortical surface. In total, this yielded 502 electrodes across selected target regions of interest.

### Data preprocessing

Neural data was preprocessed offline using a custom Python pipeline. Raw iEEG signals were first band-pass filtered between 1 and 250 Hz, and power line noise was removed using notch filters at 50 Hz and its harmonics. Signals were then re-referenced using an electrode shaft reference (ESR)^70^, in which the mean signal across all contacts on a shaft was subtracted from each contact at every time point. This reduces artifacts shared along the shaft and emphasizes local neural activity. Each channel was subsequently z-scored across the full recording session.

For spectral analyses, signals were band-pass filtered into the desired frequency range (e.g. theta 4-8 Hz) using fourth order zero-phase Butterworth filters applied in a forward and backward pass, avoiding phase distortions. Band power was obtained by taking the absolute of the Hilbert transform, subsequently smoothing it with a centered 250 ms Gaussian Kernel and z-scoring per channel.

### Experimental paradigm

Participants performed the task while seated comfortably in their private hospital room, with all instructions given in Dutch by one of the researchers. Each participant completed 50-100 trials of a computerized sequential visuospatial working memory task (Fig. 1). In each trial, a 4 × 4 grid was displayed, in which a path of seven tiles was revealed one tile at a time. Paths always progressed from the bottom to the top of the grid, with each tile appearing horizontally or vertically adjacent to the previous one, but never diagonally. Each tile was shown for 500 ms and was immediately replaced by the next tile, resulting in an encoding period of 3.5 s. Because the complete path was never visible at once, participants had to mentally integrate the individual tiles into a coherent path, which could only be completed during late encoding and after the final tile had been presented. Participants then reproduced the path by clicking the tiles in the correct order with the mouse cursor. Correctly selected tiles turned green, whereas an incorrect selection turned red and ended the trial, after which the next trial started following a delay of 2-2.5 s.

Memory load was determined by path complexity, with paths divided into two categories. Low-load paths contained two turns or followed a regular geometric pattern, such as a staircase from the bottom left to the top right of the grid. High-load paths contained three to five turns and did not follow a geometric pattern, resulting in more complex shapes that were harder to remember (all individual paths are shown in Supplementary Fig. 1).

### Behavior

Behavioral performance was quantified with the success rate, defined as the percentage of correctly completed trials. Additionally we analyzed the completion time and error likelihood per memorized tile. We tested for the difference between high and low load using a logistic mixed-effects model, with trial outcome (correct or incorrect) as the dependent variable, memory load as a fixed effect, and a random intercept and random slope for load per participant. The load effect was assessed with a Wald z-test and reported as an odds ratio, with the same procedure repeated for the completion time (see Fig. 2a-d).

### Spectrotemporal analysis

To quantify task-related changes in band power, we compared the encoding period (0 to 3.5 s) to a pre-encoding baseline (−1 to 0 s) for each electrode. For every successful trial, band power was averaged within both windows, and the two windows were compared across trials using a two-sided paired t-test, testing each electrode against its own baseline (Fig. 2e). We further examined the temporal dynamics of band power by baseline-correcting the power time series and averaging across all electrodes within each region of interest. Significance testing against baseline was performed at each point in time using a paired t-test across electrodes (see Fig. 2f).

Time-frequency representations were computed using a short-time Fourier transform with a 250 ms Tukey window and 95% overlap, restricted to frequencies between 1 and 200 Hz. For each frequency bin, power was z-normalized against the pre-encoding baseline and subsequently smoothed in time and frequency using a Gaussian kernel. Significance testing against baseline was performed for each time-frequency bin using a paired t-test, with FDR correction for multiple comparisons. Significant bins (p < 0.01) are shown at full opacity and outlined in black, whereas non-significant bins are shown at reduced opacity (Fig. 2f).

Next, we compared power between conditions, contrasting low- with high-load trials and successful with unsuccessful trials (Fig. 2g, Fig. 3d). For each electrode, power was averaged within the given window (e.g., encoding) and tested against the pre-encoding baseline as well as between conditions. For both comparisons, we fitted linear mixed-effects models that test for differences between conditions while correcting for variability across participants and electrodes nested within participants, modeled as random intercepts.

### Ramping memory load

To test whether theta power in the PFC showed ramping dynamics during encoding, we computed Pearson’s correlation coefficient between time and baseline-corrected theta power across trials for each electrode. Channels with a significant positive or negative correlation were then used to estimate their spatial distributions along the medial-lateral axis of the PFC via kernel density estimation (KDE). Differences between the distributions of all, positively correlated, and negatively correlated channels were assessed using a two-sample Kolmogorov-Smirnov test (Fig. 3b lower panel).

### State space model

Population-level theta dynamics in the dmPFC and ACC were further examined using a state-space approach, which captures the joint activity of many electrodes in a lower-dimensional space. For each theta-responsive electrode, trial-averaged theta power was computed separately for low- and high-load trials over the course of encoding and retrieval and downsampled to 50 Hz. The resulting time courses of both load conditions were concatenated, yielding a data matrix with electrodes as features and time points as observations. Analogous to previous work^71^, principal component analysis (PCA) was then applied to reduce the electrode dimension while preserving the temporal and load structure of the data. Projecting the low- and high-load time courses onto the first two principal components yielded neural trajectories through a two-dimensional state space, together explaining 67.2% of the variance (PC1: 47.2%, PC2: 20%; Fig. 3e).

### Inter-regional coupling

Low-frequency inter-regional coupling was assessed using pairs of simultaneously recorded theta-responsive electrodes, while excluding pairs located on the same shaft to avoid coupling driven by shared reference signals (number of electrode pairs and individual electrodes used for network analysis in Supplementary Fig. 3). We chose imaginary coherence as a non-directional measure of neural synchrony^50^, as it is resistant to zero-lag interactions arising from volume conduction, a common reference, or brain-wide shared noise, thus reflecting genuine time-lagged coupling between regions.

Absolute imaginary coherence was computed for each pair across trials in the delta and theta range separately, after subtracting the trial-averaged evoked response to isolate induced activity. Spectral estimates were obtained using a multitaper approach with 1 s windows, a time-bandwidth product of NW = 2 (three DPSS tapers, ±2 Hz spectral smoothing), and 100 ms steps. For each pair, the chance level, estimated from trial-shuffled surrogates, was subtracted, and the resulting imaginary coherence was z-scored against the pair’s own pre-encoding baseline (−1 to 0 s) and later averaged across all windows within the respective time interval (e.g., early encoding, 0 to 2 s; Fig. 4b). Task-related coupling was tested against baseline using linear mixed-effects models, with random intercepts for participants and for individual electrodes to account for electrodes contributing to multiple pairs. For visualization, baseline-normalized imaginary coherence was additionally averaged across pairs and displayed both as a time-frequency representation and as a theta-coherence time course (Fig. 4c).

Next, we tested periods of significant coupling for directionality using spectral Granger causality (GC). We chose bivariate over conditional GC because simultaneous coverage of all regions of interest was available in only a subset of participants, and because conditioning on recorded regions would still not account for common input from unrecorded structures such as the thalamus.

Signals were first downsampled to 64 Hz using a zero-phase FIR anti-aliasing filter, which preserves the low-frequency dynamics of interest while lowering computational demands and allowing long time lags to be modeled with fewer parameters. For each pair, a bivariate vector autoregressive (VAR) model of order 30 was fitted to all trials jointly, corresponding to a maximum lag of 470 ms, with control analyses using model orders of 40 and 50 yielding comparable results (see Supplementary Fig. 4b, d). Spectral GC was then derived for both directions using Geweke’s frequency-domain decomposition^72^ and averaged over the frequency band of the respective coupling effect (e.g., 4–8 Hz).

To estimate chance levels, we computed GC on trial-shuffled data within each pair (500 surrogates), thereby disrupting the trial-by-trial temporal correspondence between channels while preserving each channel’s spectrum and autocorrelation. Any GC arising solely from the consistent alignment of trials to task events is thus retained in the surrogate distribution. Task-related GC values from the unshuffled data were then tested against its own surrogate baseline using a one-sided linear mixed-effects model, and the two directions were compared with each other using a two-sided model (Fig. 4d, e). We further tested robustness by reversing the signals in time, which should invert the dominant direction of influence if it reflects genuine temporal precedence (see Supplementary Fig. 4a, c).

Lastly, we estimated the time delay between coupled regions from the phase difference of their oscillations at the coupling frequency. Signals were downsampled to 128 Hz, restricted to the time segment showing significant coupling, and band-pass filtered to the respective frequency band using a fourth-order zero-phase Butterworth filter (e.g., late encoding, 2-4 s, 4-8 Hz). Instantaneous phase was obtained via the Hilbert transform, and for each pair, the phase difference was averaged across time points and trials. To account for the periodicity of phase (since one region leading by 90° is equivalent to the other leading by 270°) and possible polarity inversions, phase differences were folded into the range of −90° to 90°. Phase differences were then converted into time delays using the center frequency of the respective band (e.g., 90° corresponds to 100 ms at 2.5 Hz, Fig. 4d, e).

## Data availability

In line with an open science approach, we are publicly sharing all data (doi.org/10.6084/m9.figshare.35276731) to recreate the result. Source data are provided with this paper.

## Code availability

All code necessary to recreate and extend our work is available under github.com/paulweger/FrontalMidlineTheta.

## Acknowledgements

We sincerely thank all patients and technicians at the Kempenhaeghe epilepsy monitoring unit for their valuable contributions to this study. Their willingness to support the study beyond the regular clinical schedule was essential to its successful completion.

## Author contributions statement

P.W., M.V., I.v.S., and J.P.v.D. recorded the data. P.W., C.H., Y.T., P.L.K. designed the experiments. P.W., C.H. analyzed the data. P.W. wrote the first draft of the manuscript. All authors have read and approved the final manuscript and consent to its publication.

