## Supplementary Figures for "Frontal midline theta top-down modulates hippocampus during sequential working memory integration"

### Supplementary material

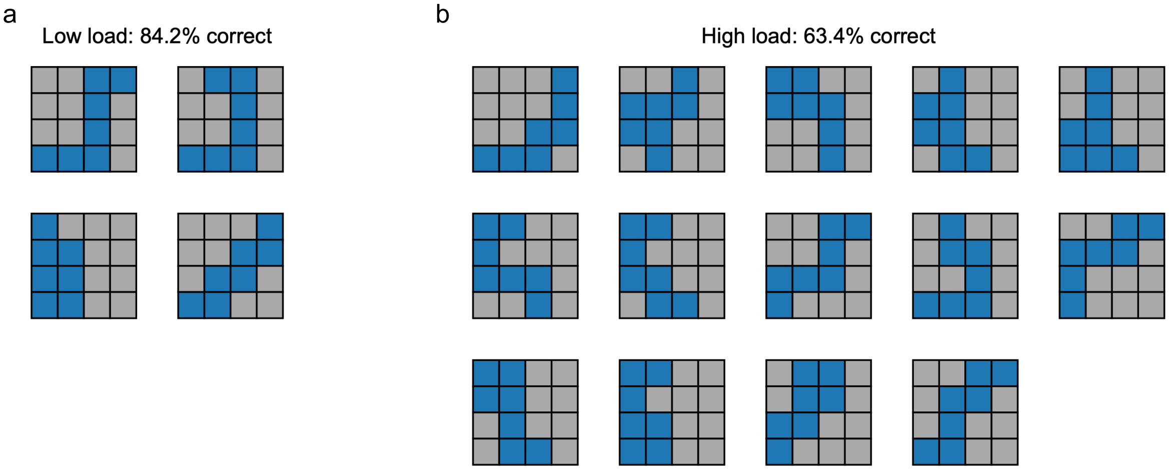


**Supplementary Figure 1. All paths, categorized as high- or low-load, excluding translated, rotated, or mirrored versions. a**, Low load paths with 2 turns or a regular geometric pattern. **b**, High load paths with 3 or more turns without a regular pattern.

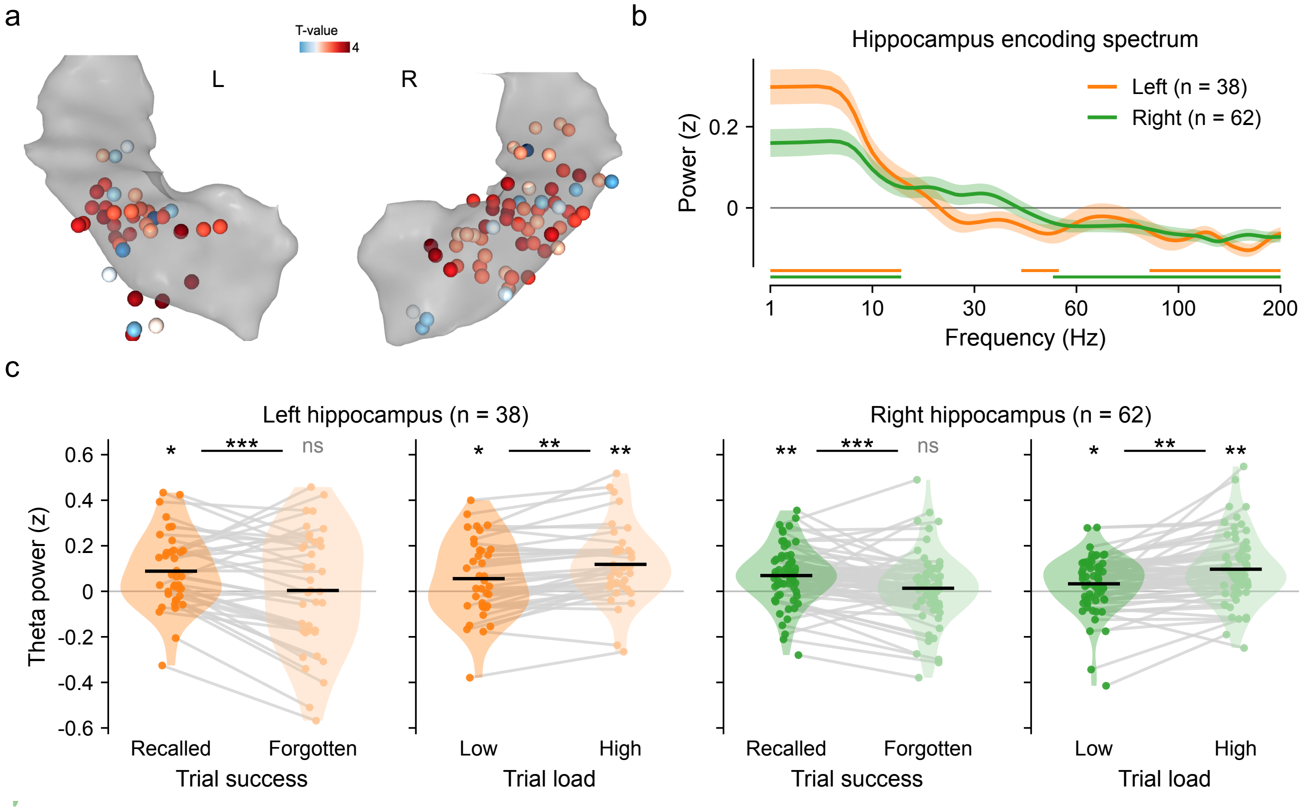


**Supplementary Figure 2. Bilateral hippocampal analysis showing comparable effects across hemispheres.** **a**, Theta power during encoding in the left and right hippocampus. **b**, Encoding spectrum of the bilateral hippocampus relative to the pre-encoding baseline. Bars indicate statistically significant effects ($p < 0.05$, two-sided Welch's $t$-test). **c**, Encoding theta power as a function of trial success and difficulty, shown separately for the left and right hippocampus (as in Fig. 2g). Significance relative to baseline and between conditions was assessed using linear mixed-effects models, accounting for participant- and electrode-level effects.

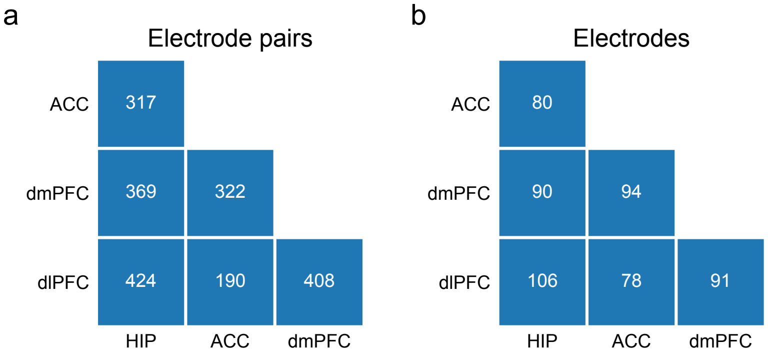


**Supplementary Figure 3. Electrode metrics for network analysis.** **a**, Number of simultaneously recorded electrode pairs used for analysis. **b**, Number of individual electrodes contained within the electrode pairs

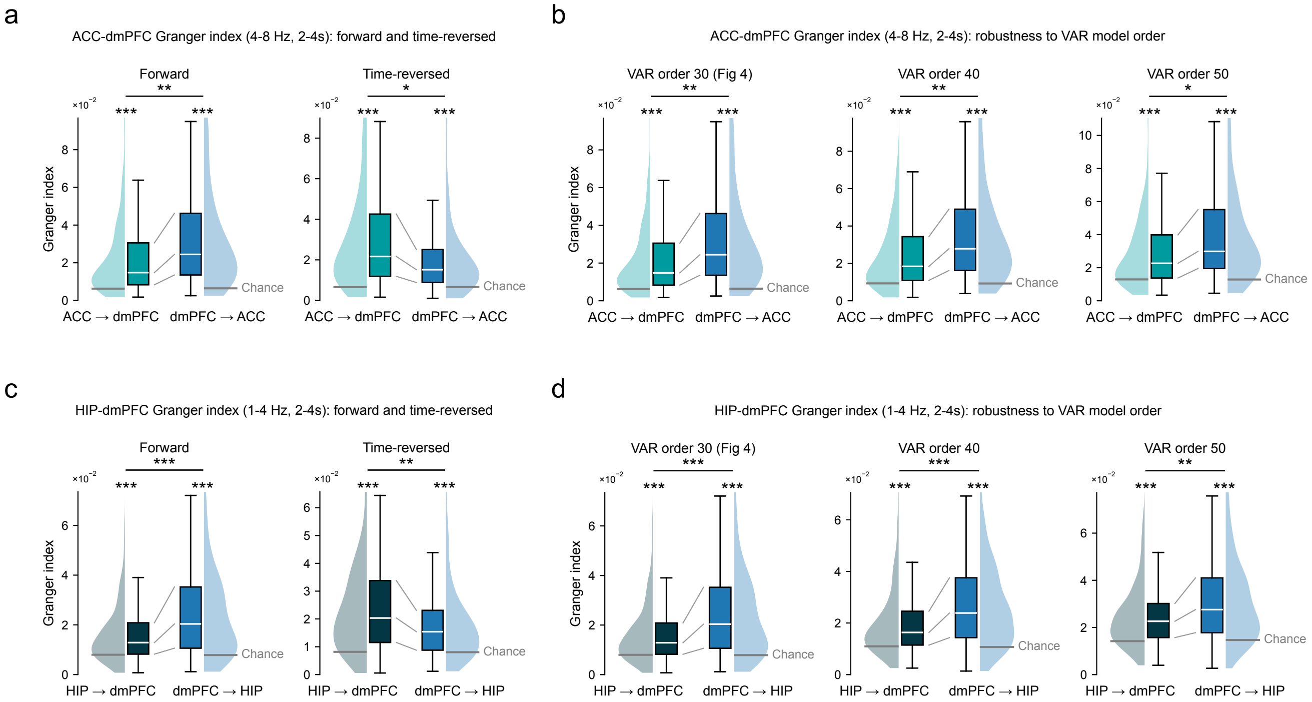


**Supplementary Figure 4.** **Robustness of Granger causality estimates.** **a, c**, Granger causality computed on forward and time-reversed signals. Time reversal inverts the dominant direction of influence. **b, d**, Granger causality across VAR model orders of 30, 40 and 50, corresponding to maximal lags of 469, 625 and 781 ms (frequency resolution of 2.1, 1.6 and 1.3 Hz, respectively). All statistical comparisons (against a surrogate-shuffled baseline and between directions) were performed using linear mixed-effects models.
